# Fabrication of a Heart-on-a-Chip Platform for Scalable Cardiomyocyte Functional Analysis

**DOI:** 10.64898/2026.12.08.772190

**Authors:** Michelle Fleermann, Elvira Zomer-Wessels, Tony Gouriye, Martin Bennink

## Abstract

The development of scalable and cost-efficient in vitro cardiac models remains a central challenge for translational disease modelling and drug screening. Here, we present a modular, low-cost Heart-on-a-Chip platform that integrates microfluidic chip fabrication strategies and controlled electrical stimulation for functional arrhythmia research. The system is based on a multilayer architecture fabricated using laser-cut PMMA, pressure-sensitive adhesive bonding, and sputter-deposited electrodes, enabling rapid prototyping, reproducible manufacturing, and automated liquid handling. A single chip array accommodates four chips with each six independently addressable culture channels with individual electrical control.

Electric field simulations were performed to optimize electrode geometries and predict stimulation efficiency. Functional validation was conducted using HL-1 mouse atrial cardiomyocytes and human induced pluripotent stem cell–derived cardiomyocytes, including ventricular and atrial subtypes. The platform supports high cell viability, stable monolayer formation, and controlled electrical pacing. Ventricular cardiomyocytes were reliably paced using low stimulation voltages below the electrolysis threshold, enabling safe long-term stimulation. Atrial cardiomyocytes required higher stimulation voltages of 2-3 V due to intrinsic pacemaker activity.

Cost analysis demonstrates a substantial reduction in material costs compared to commercially available electrically active culture systems, with electrode fabrication representing the dominant cost component and a key target for future optimization through alternative materials and scalable deposition technologies.

Collectively, this platform establishes a scalable, economically viable, and biologically functional Heart-on-a-Chip system that integrates engineering feasibility with physiological relevance, providing a robust foundation for high-throughput cardiac disease modelling, atrial fibrillation research, and drug screening applications.

## Introduction

Atrial fibrillation (AF) is among the most prevalent cardiac arrhythmias worldwide and represents a major contributor to global morbidity and mortality. Patients with AF exhibit a 4-5 fold increased risk of stroke, while the lifetime risk of developing AF is approximately 25% among adults over the age of 40 [1]. AF is characterized by rapid and chaotic electrical activity in the atria of the heart, arising from ectopic electrical impulses originating in and around atrial tissue rather than exclusively from the sinoatrial node [2]. This leads to rapid, irregular atrial contractions and turbulent blood flow, which significantly increases thrombus formation risk [3]. Due to the complex, multifactorial pathophysiology of AF, there is a critical need for reliable and predictive disease models to support mechanistic research and drug development [4] [5].

Animal models have traditionally been used for preclinical screening and have contributed substantially to cardiovascular drug development. However, these models suffer from several fundamental limitations. In small animals, AF rarely occurs spontaneously and usually requires artificial induction, which poorly reflects the natural disease progression in humans. Larger animal models more closely replicate spontaneous AF due to greater cardiac size and electrophysiological complexity, however these models require invasive procedures, are associated with high experimental costs and raise significant ethical concerns [6] [7]. Moreover, interspecies differences in cardiac physiology, metabolism, and genetics limit translational relevance and contribute to false-positive and false-negative outcomes in drug toxicity and efficacy testing [5].

To address these limitations, Heart-on-a-Chip (HoC) systems have emerged as in vitro platforms that more accurately replicate human cardiac physiology [8]. Over the past 15 years, Organ-on-Chip (OoC) technology is presented as a major contributor to lower drug development costs and duration [9]. However, standard implementation of these models in the pharmaceutical industry has not been realized yet. Early Lab-on-a-Chip systems were primarily fabricated from glass substrates, which are fragile and require sophisticated production technologies, leading to high product costs [10]. Later developments transitioned toward PDMS-based organ-on-chip platforms due to their ease of fabrication and biocompatibility. However, PDMS exhibits strong absorption of lipophilic compounds, severely compromising pharmacological testing [11]. Consequently, alternative thermoplastic materials such as PMMA, COC, PC, and PS have been adopted, enabling faster prototyping and scalable manufacturing through modern fabrication technologies like laser cutting, micro milling and 3D printing [12] [13] [14].

In recent years, increasingly complex HoC models have been reported, including triculture systems comprising cardiomyocytes, endothelial cells, and fibroblasts, and even fully integrated micro-heart constructs [15] [16]. Although these advanced systems offer improved physiological relevance, they are typically limited to single-experiment platforms, require highly specialized personnel, and are susceptible to experimental variability and failure [8]. As a result, they are poorly suited for standardized drug screening pipelines and remain unattractive for large-scale pharmaceutical implementation.

The pharmaceutical industry, however, prioritizes high-throughput, scalable, and automation-compatible platforms [17] [18]. Current high-throughput fabrication approaches often rely on complex materials and processes. For example, Wu et al. demonstrated a hot-embossing-based system using elastic composite wires composed of thermoplastic elastomer and CdSe/ZnS quantum dots, which were incorporated to enable fluorescent cell imaging [19]. The latter however raise toxicity concerns and limit scalability. Furthermore, PDMS-based casting approaches are intrinsically incompatible with industrial-scale manufacturing and high-throughput production. Although significant progress has been made in HoC development, true high-throughput cardiac platforms remain scarce. Emerging systems such as River Biomedics’ heart strip platform and Tara Biosystems’ Biowire system are still under development [20] [21]. Large-scale production approaches for human induced pluripotent stem cell (hiPSC) derived cardiac microtissues have been demonstrated by de Korte et al., and electrical pacing has been identified as a critical factor for cardiomyocyte maturation and reproducible pharmacological testing [22] [23]. Sustained low-voltage pacing over extended periods (>48h) is essential for achieving physiologically representative maturation states.

Here, we present a HoC platform designed with a focus on low production cost, scalability, and automation compatibility, thereby enabling realistic translational implementation. The system is based on CO_2_ laser-cut PMMA layers bonded with double-sided medical-grade adhesive tape, allowing rapid and scalable fabrication. The design follows a standard 96-well plate format, enabling automated liquid handling via pipetting robots and reducing personnel-associated maintenance costs. Electrical stimulation is achieved using integrated electrodes, whereas we examined the performance of bar electrodes and interdigitated electrodes. Both are fabricated via sputtering of a titanium adhesion layer onto PMMA followed by gold deposition.

Proof-of-concept validation was performed using mouse HL-1 cells, followed by hiPSC-derived cardiomyocytes, including ventricular and atrial subtypes [24] [25]. Contractile activity was observed via brightfield microscopy. Video recordings were analysed using the ImageJ plugin MUSCLEMOTION, an open-source software tool that determines dynamic changes in pixel intensity between image frames and expresses the output as a relative measure of movement during muscle contraction and relaxation [26]. With this tool we were able to measure time-to-peak, amplitude, relaxation time and contraction duration of spontaneously beating and paced cardiomyocyte monolayers.

By combining scalable manufacturing with integrated electrical stimulation in a standard 96-well format, this work aims to establish a practical Heart-on-a-Chip platform for future high-throughput cardiac drug screening applications.

## Materials and Methods

### Platform design and fabrication

The chip holder was designed in SolidWorks based on the dimensions of a standard 96-well plate format and fabricated via 3D printing using an Ultimaker S5 printer (Ultimaker B.V.) and Ultrafuse 2.85mm PLA filament (BASF). The design files (.stl) are provided in the Supplementary Information. Six threaded nuts were thermally embedded on the bottom side using a Nutopress heat insert press kit (Mintion) to enable mechanical fixation of the electrical interface.

The electrical interface lid was fabricated from a 4-mm thick PMMA sheet (GS variant; Pyrasied) using a CO_2_ laser cutter (Epilog Laser Fusion Pro 36). The plate was patterned with 48 electrical access ports for pogo-pin connections and six mechanical fixation holes. Round-head pogo-pins (Type P125-D) were fixed using acrylic adhesive (Kombi Plastic; Bison).

### Chip fabrication

Chip layers were designed in Adobe Illustrator (design files provided as Supplementary Data). A three-layered chip was fabricated from two 1-mm PMMA sheets for the top and bottom layer, and one 2-mm PMMA sheet for the middle layer (GS variant; Pyrasied). Double-sided pressure-sensitive adhesive (PSA) (MCS foil-008, ChipShop) was used for layer bonding.

PMMA and PSA were laser cut. The cover mask was fabricated from electrostatic foil (Maegis B.V.) using a print-and-cut system (Roeland TrueVis). Electrodes were deposited using a QuorumTech Q300T sputter coater by applying a 5 nm Ti adhesion layer, followed by a 100 nm Au conductive layer. Luer-lock connectors (Fluidic 302; ChipShop) were attached to inlet/outlet ports using PSA.

### Coating and Cell seeding

Chips were sterilised using UV light for 10 minutes, and rinsed with PBS (14040-091; Gibco). Channels were precoated with gelatin (0.02%; G6650; Sigma) for HL-1, with fibronectin (10 μg/mL; 354008; Corning) for aCMs, or with Matrigel GFR (0.1mg/mL; 354230; Corning) for vCMs. Ncyte® atrial cardiomyocytes (M0832-001-28E24; Ncardia) were cultured according to the supplier protocol. iPSC derived ventricle cardiomyocytes and HL-1 were kindly provided by B. Brundel from the Amsterdam University Medical Center (department of physiology, AUMC, The Netherlands). Ventricle CMs were cultured as described by the group of J. van der Velden from the AUMC [27]. HL-1 originate from William C. Claycomb and were cultured as described previously [25]. 100,000 hiPSC derived cardiomyocytes were seeded in each culture channel, whereas for HL-1 50,000 cells per channel were used. Culture medium was refreshed twice a day. Electrical stimulation was carried out as soon as synchronized contractions were observed, or in case of HL-1, a confluency of >90% was reached, usually for all cell types after 3-4 days.

### Assays

Viability staining of cardiomyocytes was done using NucBlue® for nuclei and NucGreen® to identify dead cells (R37609; Invitrogen), by addition of 2 drops of both stains per mL medium. After 15 minutes of incubation, cells were imaged using a fluorescent microscope with DAPI and GFP filters (EVOS M7000, ThermoFisher). The calcium transient in HL-1 cells was visualized using Fluo-4. Cells were washed once by pre-warmed Tyrode and subsequently supplied with Tyrode supplemented with 2µM Fluo-4 (ab241082; Abcam). After one hour of incubation, cells were washed twice with Tyrode solution prior to GFP fluorescence microscopy.

### Pacing and readout

Electrical stimulation was done using biphasic block pulses (Myopacer; IonOptix). HL-1 cells were paced at 1 Hz with a pulse duration of 10ms and a voltage of 10V. iPSC derived vCMs were paced with a pulse duration of 5ms and a voltage of 1V, whereas for iPSC derived aCMs 5ms and a Voltage of 2-3V was used. The stimulation voltage was determined by identifying the minimum voltage required to achieve reliable 1 Hz pacing. This was done by increasing the voltage by increments of 0.5V. Contractile activity of cells was followed using video recording under brightfield microscopy (EVOS M7000; ThermoFisher) equipped with an EVOS onstage incubator.

### Data analysis

Recording files were converted to AVI format using VirtualDub. During conversion, videos were processed in ‘full processing mode’ and exported with uncompressed RGB/YCbCr settings to prevent loss of image information. The converted AVI files were analysed using MUSCLEMOTION in ImageJ. Contractile activity was quantified by calculating pixel intensity differences between a reference frame and subsequent frames using image subtraction. The number of pixels with non-zero intensity after subtraction was used as a measure of tissue movement. Output datapoints, contraction and velocity plots were generated by the software and further processed in Microsoft Excel for custom graph visualisation. Contraction traces were plotted as contraction (a.u.) against time (ms). The traces were used to identify parameters; contraction duration (onset to end of relaxation), time-to-peak (onset to peak contraction), relaxation time (peak contraction to end of relaxation) and peak-to-peak time.

## Results

### Design chip production

The platform frame was designed in a standard 96-well plate format, with the positioning of the fluidic inlets and outlets aligned with the individual well positions on the well plate enabling direct compatibility with established biological laboratory infrastructure and automated liquid handling systems (Figure 1A). For example, the open-source pipetting helper imaging lid (PHIL) can be placed in the incubator to perform automated medium exchange [28].

**Figure 1:**
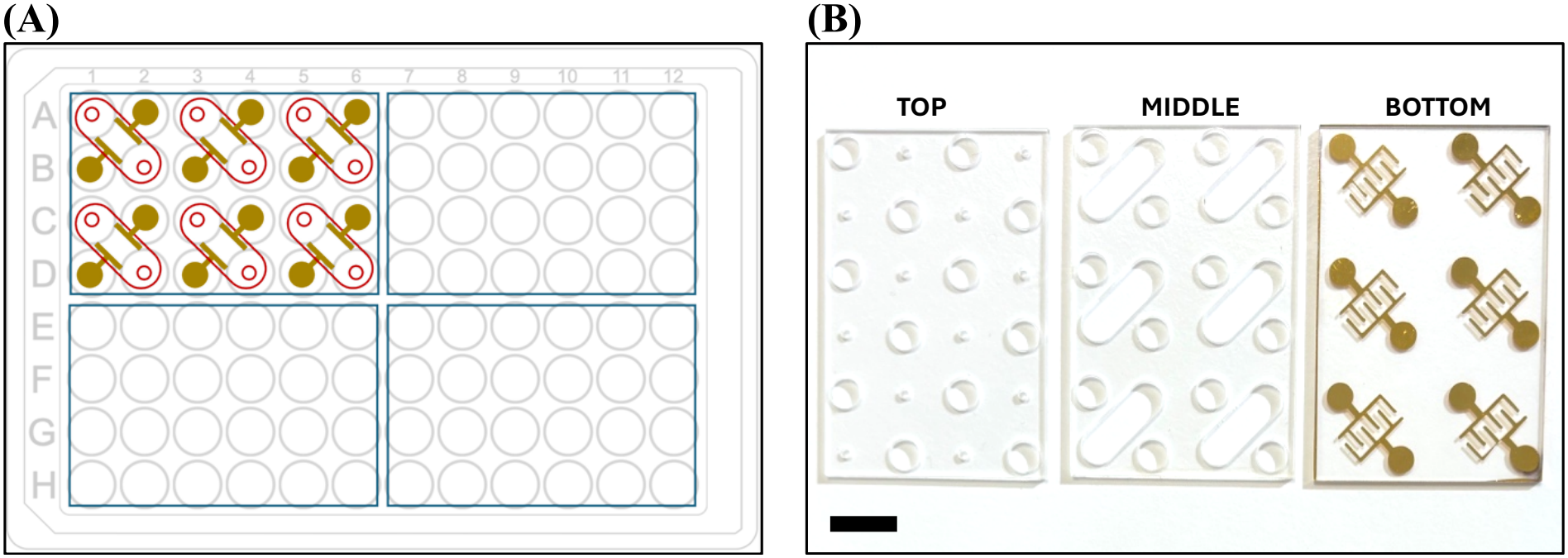
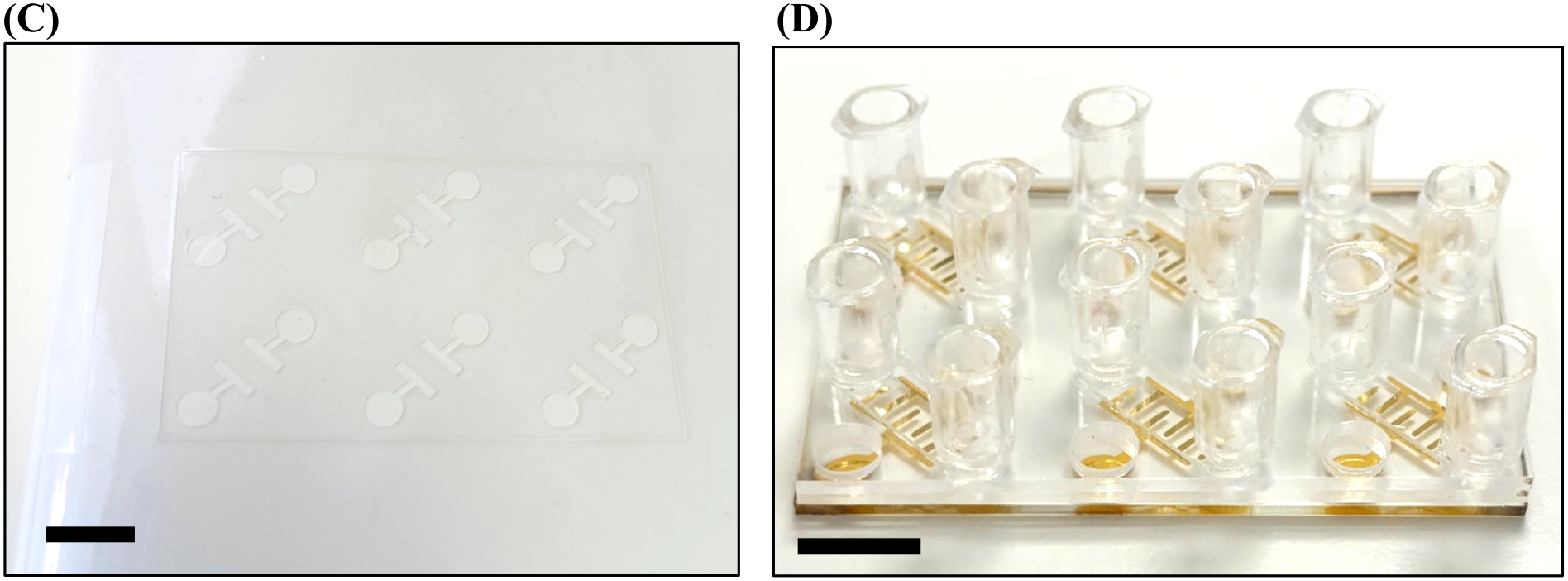
(A) The design of the HoC model platform is based on the 96 well plate format. Fluidic and electrical connections align with the position of individual wells. (B) The chips are based on a three-layered setup featuring electrodes on the bottom layer, the fluidic channel in the middle layer and connection ports in the top layer. (C) An electrostatic foil is used to cover the chip for sputtering of bar and interdigitated electrodes. (D) Assembled chip after bonding. Luer lock connectors attached to the chips serve either for fluidic connection to a pump system or as medium reservoirs when medium exchange is realized by pipetting. Scale bars = 1cm.

The microfluidic chip consists of a three-layer architecture. The bottom layer contains the electrodes, the middle layer incorporates the culture channels and electrical connection ports, and the top layer includes the corresponding electrical connection ports as well as the fluidic inlets and outlets (Figure 1B). The chip holder accommodates four chips, each containing six independent cell culture channels, yielding a total of 24 individually channels per platform (Figure 1A). Each channel is equipped with an individual electrode pair, allowing independent electrical stimulation control per channel. Electrode deposition was achieved using a sputter mask fabricated from electrostatic foil. The electrode pattern was transferred to the foil using a print-and-cut fabrication system, enabling reproducible pattern definition (Figure 1C). The mask was manually aligned on the PMMA substrate prior to deposition, introducing a positional tolerance of approximately ±1mm. To compensate for this alignment uncertainty and ensure reliable electrical interfacing, the electrode contact pads were designed with a diameter of 4.5mm, allowing reliable contact with the round-head pogo-pins (2.5mm diameter).

To enable robotic medium exchange, the chips are equipped with connectors. This configuration allows positional tolerance for robotic pipette tips and improves operational robustness. The connectors also function as medium reservoirs for static culture conditions. In addition, the integrated Luer-lock connectors enable optional continuous perfusion when coupled to pump systems (Figure 1D).

### Electrode configuration simulation

Two electrode configurations were evaluated: bar electrodes and interdigitated electrodes (IDEs). Previous studies have demonstrated that hiPSC-derived cardiomyocytes require electric field strengths in the range of 1–6 V/cm to achieve synchronized contraction and an enhanced maturation state [29]. Both configurations were evaluated using finite-element simulations in COMSOL Multiphysics. Simulations were performed using a relative permittivity of RPMI culture medium of 73.2 [30], an electrical conductivity of 1.47 S/m [31], and a dynamic viscosity of 0.958 ± 0.032 mPa·s [32]. It was assumed that the confluent cardiomyocyte monolayer had an average thickness of 18 µm [33].

The bar electrode configuration produced a homogeneous electric field distribution with a field strength of 2.5 -5 V/cm (see Figure 2D). Close to the electrodes, the electric field strength increases exponentially due to joined field lines. This can lead to an overstimulation of cells within a distance of 0.2 mm from the electrodes. Therefore, the central region between the electrode pairs should be considered, as the electric field strength in this region is optimal for stimulation.

**Figure 2:**
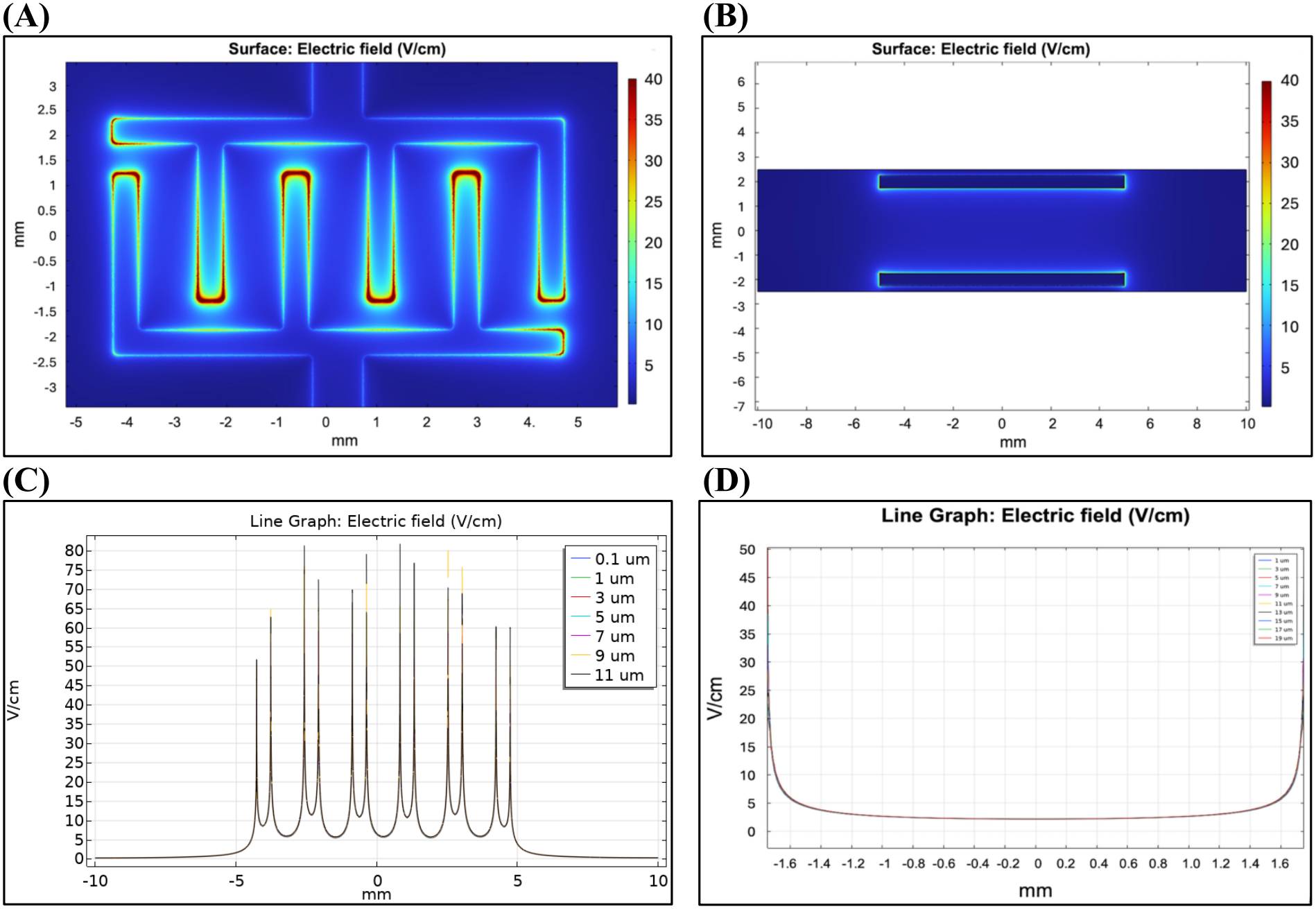
Electric field strength simulations showing the top view of (A) IDE and (B) bar electrode configurations, demonstrating a more homogeneous field strength distribution for bar electrodes. (C,D) A horizontal cross section of the fluid channel was used to plot the field strength magnitude with varying electrode thicknesses. For both, (C) IDEs and (D) bar electrodes, the electric field strength increases exponentially near the electrodes.

For the IDE configuration, fabrication constraints of the sputter mask and deposition process allowed a minimum electrode spacing of 1.2 mm and a finger width of 0.55 mm. The resulting pattern shows an inhomogeneous electric field strength. Simulations revealed an asymmetry in the IDE-generated electric field, attributable to geometric non-uniformity and edge effects, as visualized in Figure 2A and 2C.

For IDEs and bar electrodes, the effect of the electrode thickness is examined, ranging from 0.1 to 11, or 19 µm respectively. Simulations with an input voltage of 1V revealed that there is no significant difference for the resulting field strength. However, the peak field strength close to the bar electrodes is lower for thicker electrodes, e.g. at approximately 20 V/cm for a 19µm thick electrode, versus approximately 38 V/cm for a 7µm thick electrode. Considering the IDE structure, the same input voltage of 1V results in a higher overall electric field between 5 and 12 V/cm. However, an inhomogeneous electric field can be observed for IDEs due to peaks a every electrode finger edge. The electric field strength peaks exceed 80 V/cm.

### Stimulation interface

The assembled chip is mounted in a 3D-printed holder that includes a removable bottom plate designed to allow optical access for microscopy (Figure 3A). The system supports parallel operation of 1 to 4 chips simultaneously. Electrical interfacing is achieved using a PMMA lid equipped with pogo-pins, aligned with the electrode contact pads on the chips (Figure 3B). The protruding pogo-pins ends are connected to the external pacer using electrical alligator clips. Mechanical pressure required for stable electrical contact between the pads and pins is applied via six screws and their corresponding nuts embedded in the holder (Figure 3C). Electrical stimulation experiments were conducted in an on-stage incubator to maintain stable incubation conditions during imaging (Figure 3D).

**Figure 3:**
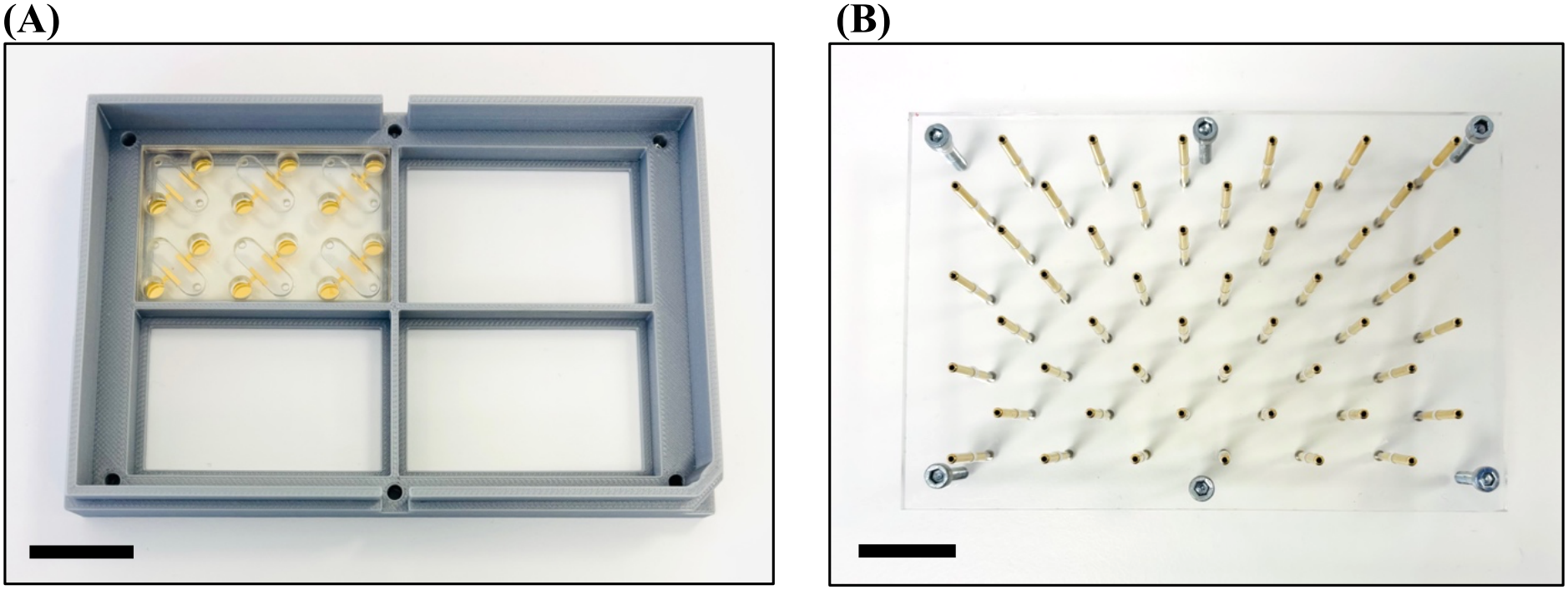
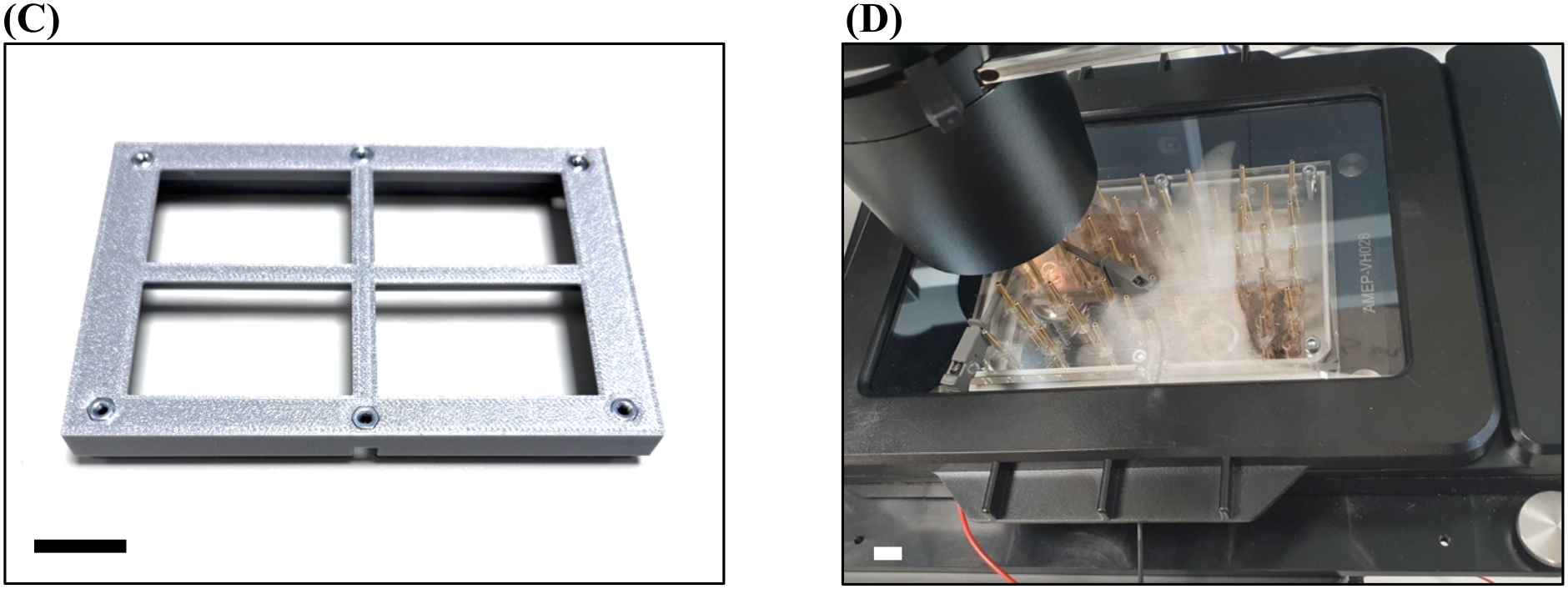
(A) 3D-printed chip holder in 96-wells plate format frame, providing space for up to 4 chips. (B) 4mm thick PMMA plate with pogopins for electrical connection are attached to the chip holder by screws. (C) Bottom view of the holder with nuts for screw tightening of the pogopin lid. (D) The HoC model platform in the onstage incubator ensures optimal conditions while imaging. Scale bars = 2cm.

### Mechanical Characterization of Pogo-Pin Contact Forces

The mechanical and electrical reliability of the pogo-pin–electrode interface was identified as a critical factor for stable and reproducible electrical stimulation. A previously used clamping mechanism using 3D printed clamps did not spread the force evenly across the chip holder and the PMMA lid with the pogo pins. As a result, electrical connectivity was inconsistent. The compression force of an individual spring-loaded pogo pin was experimentally characterized by applying known masses and measuring the resulting displacement. Four measurement points were obtained, as summarized in the table below.

**Table 1:** Experimental pogo-pin compression measurements.

| **Compression (mm)** | **Applied mass (g)** | **Force (N)** |
|---|---|---|
| 1.67 | 80 | 0.785 |
| 3.34 | 120 | 1.177 |
| 5.00 | 150 | 1.472 |
| 6.60 | 190 | 1.864 |

The applied forces were calculated using *F=mg*, where *g=9.81m/s*^*2*^ . The measurements were approximated using a linear spring model incorporating an initial preload:

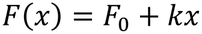

A linear regression of the experimental data yielded a spring constant of *k=0.215N/mm* and an effective preload force of *F_0_=0.433N*.

For successful electrical contact between the pogo pins and the electrodes, it was assumed that a compression distance of 1 mm would be sufficient. The required force per pogo pin is therefore:

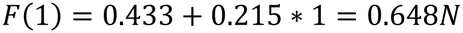

For an assembly containing 48 pogo pins operating in parallel, the total compression force is:

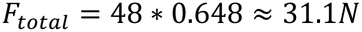

This corresponds to an equivalent mass of:

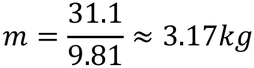

Therefore, approximately 31 N of applied force (equivalent to a 3.17 kg mass) is required to compress all 48 pogo pins simultaneously by 1 mm, assuming uniform compression and negligible additional mechanical resistance. This was resolved by incorporating the screw-based fixation, which enabled uniform and sufficient compressive force distribution across the entire pogo-pin array and ensured stable electrical coupling.

### Material costs

The material cost for a single 3D printed chip holder is approximately €1.54, while the cost per individual chip is approximately €4.44, corresponding to a cost per experimental channel of €0.74. The pogo-pin electrical interface lid introduces an additional material cost of approximately €6.69. Calculations can be found in the Supplementary Information.

By comparison, commercially available culture plate systems without integrated electrodes typically cost approximately €79, while 96-well microtiter plates with integrated electrodes cost approximately €900, corresponding to approximately €9.38 per well per experiment [34] [35]. Although machine time and personnel costs are not included in the present calculation and therefore prevent direct economic comparison, the presented system provides individual channel-level electrical control, whereas many commercial systems only allow grouped stimulation.

### Cardiomyocyte culture and stimulation

As proof-of-principle, three different cardiomyocyte models were cultured and stimulated within the platform: (1) HL-1, (2) hiPSC derived ventricular and (3) atrial cardiomyocytes.

HL-1 cardiomyocytes were precultured in flasks before replating after 3–4 days onto the chips. Cells exhibited typical cardiomyocyte morphology and continued proliferative growth (Figure 4A). Live–dead staining using NucBlue® and NucGreen® performed four days after replating demonstrated a reproducible viability of 98 ± 0.5% (n = 6) (Figure 4B). HL-1 cells exhibited only sporadic visible contractions. Therefore, intracellular calcium dynamics were visualized using Fluo-4 staining (Figure 4C). The spontaneous contraction frequency was approximately 0.5 Hz. Synchronized contractions required >80% confluency (Supplementary Video I).

**Figure 4:**
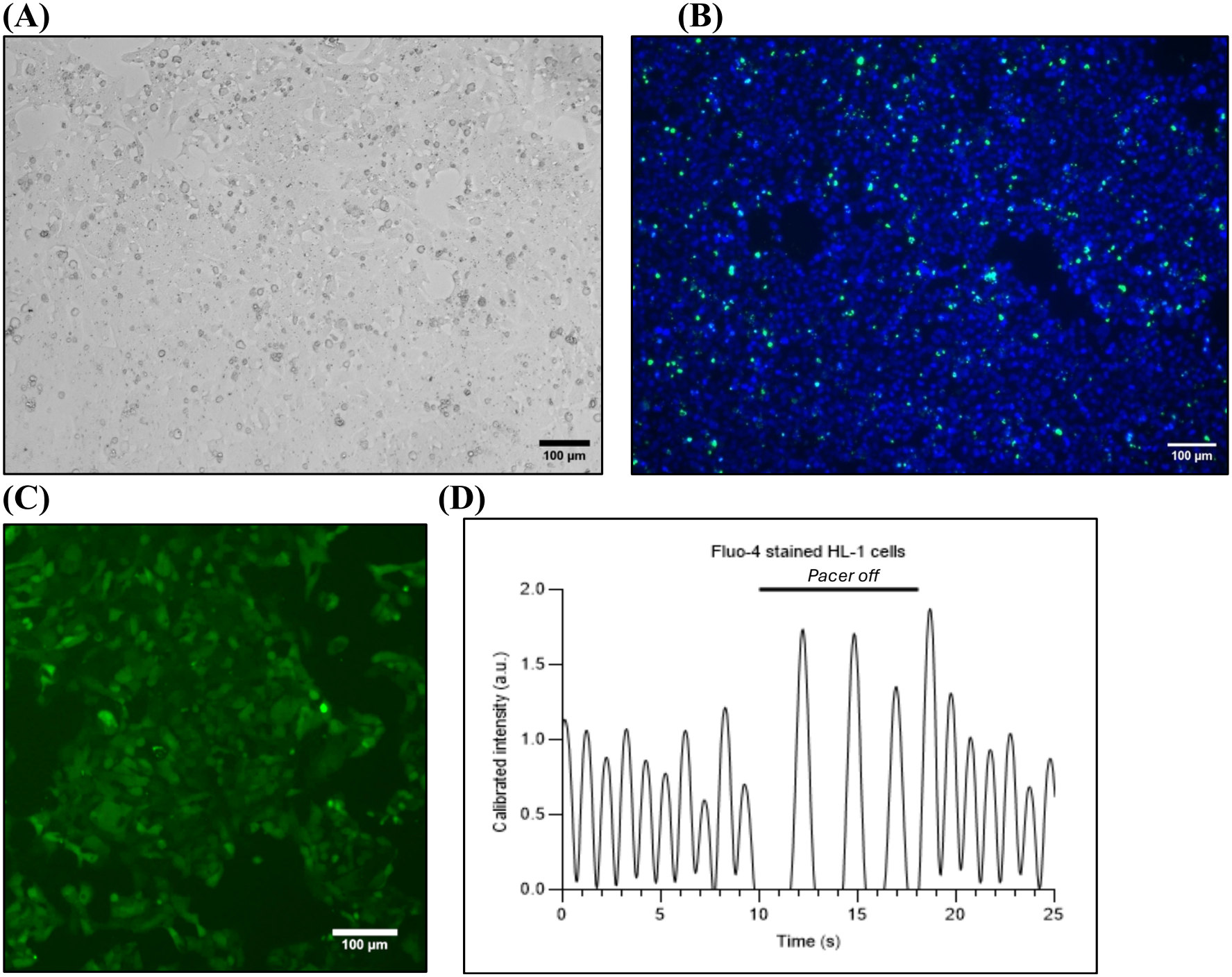
(A) HL-1 cardiomyocytes cultured in the designed chip showed typical morphology under brightfield microscopy. (B) HL-1 cardiomyocytes viability staining using NucBlue® and NucGreen® whereas blue represents all cells, whereas dead cells are highlighted in green, showing an average cell viability of 98+/-0,5% four days after seeding (n=6). (C) Ca influx is visualized using Fluo-4 staining. (D) Fluorescence intensity changes were plotted against time for HL-1 paced at 1Hz. Recordings were processed by ImageJ (baseline corrected).

Electrical stimulation with bar electrodes was more efficient compared to IDEs. This counts for all cardiomyocyte types tested. In our experiments, the voltage threshold for effective stimulation was comparable for IDEs and bar electrodes. However, cells stimulated with IDEs also often cramped, showed unsynchronized contractions or stopped contracting. Bar electrodes were therefore used for the subsequent pacing experiments. Spatial heterogeneity in electrical stimulation response was observed across the culture channels, with cardiomyocytes near the electrode exhibiting faster and more robust contractions than cells located centrally between electrode pairs.

Electrical pacing of HL-1 at 1 Hz revealed a required voltage threshold of 10–12 V, depending on the cell batch. Upon turning off the pacer, cells returned to their natural rhythm immediately, as it is shown in Figure 4D. Increasing pacing voltages resulted in higher fluorescent signal intensities. However, these voltages induced electrolysis, leading to gas formation within the microchannels, which negatively affected cell viability and limited long-term stimulation. To enable pacing at lower voltages (<1.2 V) and avoid electrolysis, human hiPSC-derived cardiomyocytes were subsequently investigated.

HiPSC-derived cardiomyocyte studies traditionally focus on ventricular cardiomyocytes (vCMs). However, atrial fibrillation modelling requires atrial cardiomyocytes (aCMs) for physiological relevance. Both types were tested in this model and showed typical morphology when seeded in the chip (Figure 5A and C).

**Figure 5:**
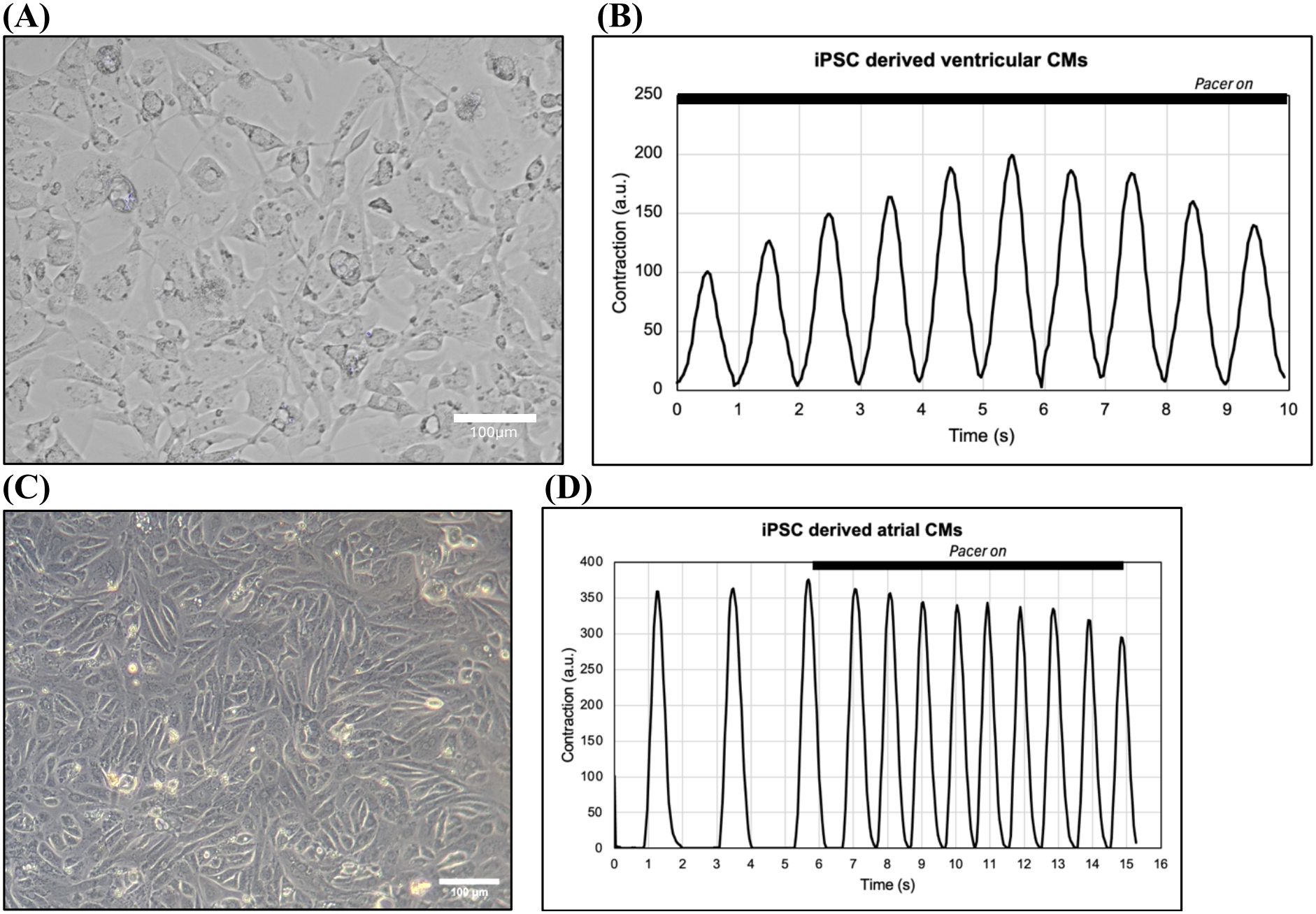
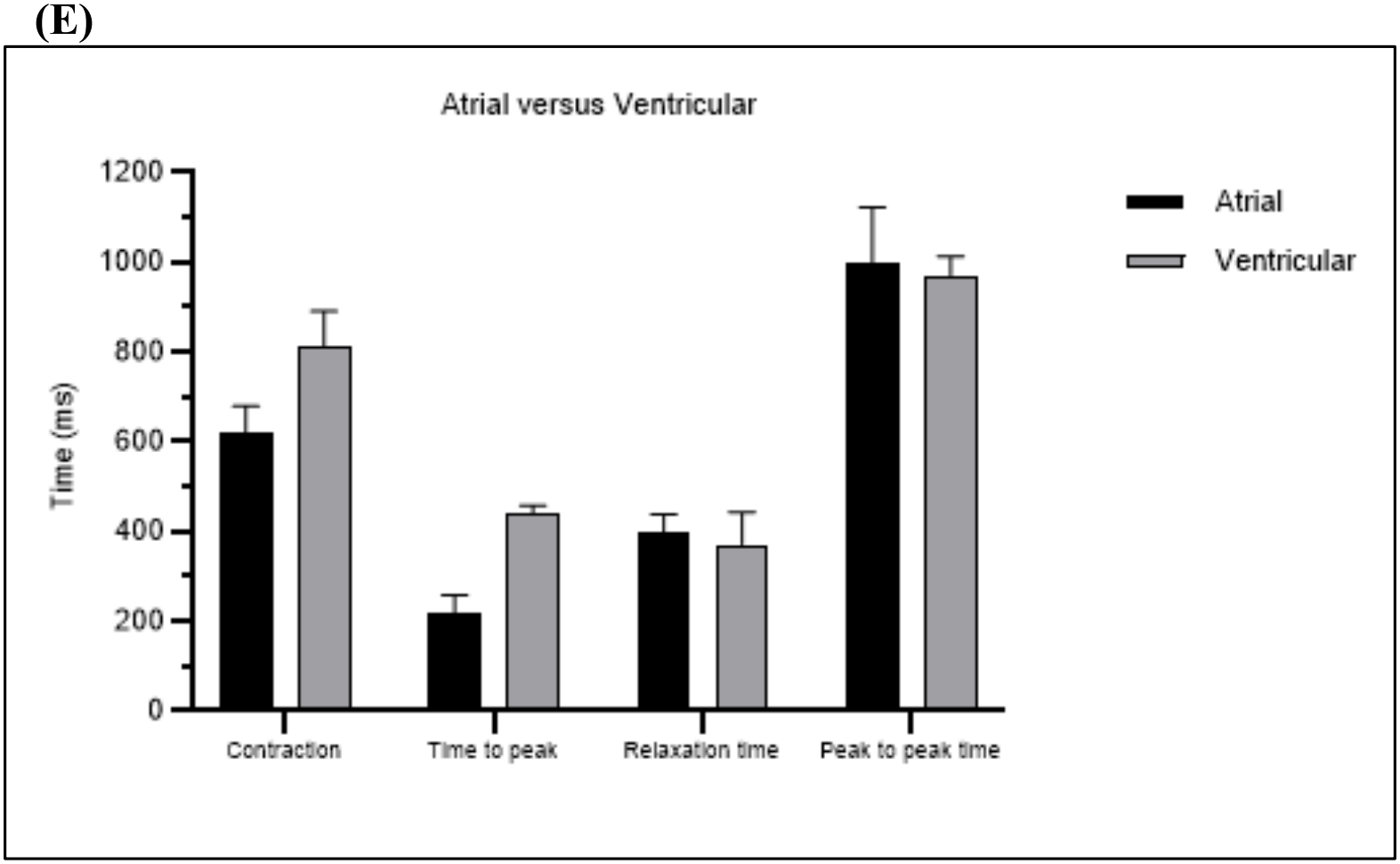
(A) Ventricular cardiomyocytes four days after replating versus (C) atrial cardiomyocytes, both types showing typical morphology in the chip. (B,D) Contraction patterns upon induction of 1 Hz pacing (baseline corrected). (E) vCMs show a significantly higher contraction duration due to a longer time-to-peak, whereas their relaxation time is shorter compared to aCMs. n_(vCMs)_=19; n_(aCMs)_=16

vCMs responded readily to electrical stimulation. Cells were successfully paced at 1 Hz using 1 V, which is below the electrolysis threshold of 1.2 V, as demonstrated by the contraction trace (Figure 5B, Supplementary Video II). This voltage regime enables safe long-term stimulation and functional analysis. In contrast, aCMs required higher stimulation voltages of 2–3 V to follow a 1 Hz pacing frequency confirmed by the contraction trace (Figure 5D, Supplementary Video III). This is attributed to the intrinsic pacemaker activity of the sinoatrial node. Competing contraction patterns were observed, reflecting both externally paced contractions and spontaneous activity originating from pacemaker-like cells. Consequently, higher stimulation voltages were required to achieve consistent capture and override the endogenous pacing activity [36] [37] [38]. When turning off the pacer, both cell types returned to their natural rhythm immediately.

Contraction analysis using MUSCLEMOTION of both hiPSC types revealed that aCMs and vCMs showed an average peak-to-peak time of 1025 ± 161ms and 994 ± 14ms, respectively, indicating that both were able to follow the pacing frequency of 1Hz. Clearly, the time series of both cell types are independent. If we assume that with every pace, a new contraction cycle begins independently of previous cycles, a permutation test can be conducted to compare the mean contraction duration, time-to-peak and relaxation time, which shows that all means are significantly different. No significant difference was found for the peak-to-peak means. However, since within-cycle independence is questionable, these test results solely provide significance indication. The overall contraction duration was longer for vCMs (750 ± 66 ms) compared to aCMs (650 ± 63 ms), due to a clearly longer time-to-peak period for vCMs (439 ± 25 ms) compared to 245 ± 33 ms for aCMs. vCMs also showed a shorter relaxation time of 311 ± 46 ms compared to 405 ± 50 ms for aCMs. The differences in contractile parameters are depicted in Figure 5E.

## Discussion

This study introduces a low-cost, automation-compatible HoC platform with demonstrated functionality across multiple cardiomyocyte models. Here, we discuss the implications of these findings for scalable cardiac modelling and highlight current limitations and opportunities for further optimization.

The stimulation response varied spatially across the culture channels, with stronger and faster activation near the electrodes.

This phenomenon can be explained by the non-uniform distribution of electric field lines, which are concentrated near electrode surfaces. The resulting local field increases the effective transmembrane potential induced in nearby cardiomyocytes. This leads to a lower stimulation threshold [39]. It was expected that IDEs would enable the use of significantly lower pacing voltages due to their higher sensitivity and reduced electrode distance. However, no voltage reduction was observed experimentally. We hypothesize that the highly non-uniform electric field generated by the IDE geometry resulted in localized regions of excessive field strength, producing heterogeneous excitation of the cardiomyocyte monolayer. This likely induced asynchronous contractions and eventual loss of coordinated contractile activity. This is supported by Simmons et al., who reviewed microsystems for cardiac stimulation and discussed how microelectrode geometry can create substantial spatial variations in field strength, making field uniformity an important design parameter for synchronized stimulation [40].

The differences in contractile behaviour between ventricular and atrial cardiomyocytes are consistent with the findings of Nollet et al. [41]. Although they used neonatal rat cardiomyocytes in their study, they directly compared atrial and ventricular contraction kinetics under electrical pacing, revealing that atrial cells reach peak contraction significantly earlier and relaxation kinetics differ between atrial and ventricular phenotypes. This directly supports the trend observed in this study, even though absolute times were shorter because neonatal rat cardiomyocytes contract much faster than hiPSC-CMs.

Cell stimulation experiments conducted outside the incubator environment resulted in deterioration of contractile performance within minutes, due to the low culture volume of approximately 150 µL per channel, highlighting the necessity of environmental control. The use of the on-stage incubator enabled consistent cell contractions during experimentation.

A major limitation identified in the current platform configuration is the high stimulation voltage required for aCMs. They require substantially higher voltages to achieve synchronized pacing, which leads to electrolysis at the electrode–medium interface, leading to disruption of the electrical field and reduced cell viability. This phenomenon imposes a constraint on the use of the platform for long-term electrical stimulation of aCMs. The elevated stimulation threshold of aCMs is biologically consistent with the presence of intrinsic pacemaker activity in atrial cardiomyocyte populations. This constraint emphasizes the importance of future optimization strategies, including improved electrode materials, surface coatings, electrode geometries, and field homogenization designs to reduce stimulation thresholds while preserving physiological relevance.

An additional factor influencing the industrial feasibility of the platform is the electrode material and deposition methodology. In the current design, the electrode fabrication process accounts for approximately 55% of the total chip material costs. The use of sputtered noble-metal electrodes, while providing excellent electrical performance and stability, significantly increases manufacturing expenses. The selection of alternative electrode materials combined with scalable deposition techniques therefore represents a major opportunity for cost reduction. In particular, manufacturing approaches such as extrusion printing of conductive inks offer a promising pathway towards low-cost, high-throughput electrode fabrication.

## Conclusion

We presented a high-throughput HoC platform specifically designed to combine low-cost fabrication, scalable production, and functional biological validation within a single integrated system. By employing laser-cut thermoplastics, pressure-sensitive adhesive bonding, and a modular 96-well-plate–compatible architecture, the platform enables rapid, reproducible, and economically viable chip manufacturing while maintaining compatibility with automated laboratory infrastructure. The cost structure demonstrates a substantial reduction in per-experiment material costs compared to existing commercial systems, supporting the potential of the technology for large-scale screening applications.

Functional validation using multiple cardiomyocyte models, including HL-1 cells and hiPSC-derived ventricular and atrial cardiomyocytes, confirmed that the platform supports robust cell culture, high viability, and controlled electrical stimulation. These results demonstrated that scalable engineering strategies can be successfully integrated with advanced human cell models. This platform therefore provides a realistic technological foundation for the development of accessible, cardiac disease and drug screening models, enabling future translation towards automated and economically sustainable animal free testing.

## Acknowledgement

We thank Thomas Aukes and Yulia Tykhonenko-Polishchuk for support on the COMSOL simulations and we thank Bianca Brundel (Amsterdam UMC) for cell supply.

## Supplementary information

Supplementary file I: Frame design (.stl)

Supplementary file II: Chip layer design (.ai)

Supplementary file III: Sputter mask/electrode design (.ai)

Supplementary file IV: Calculation material costs (.xlsx)

Supplementary video I: Fluo-4 stained spontaneous contractions of HL-1 cells

Supplementary video II: Fluo-4 staining of 1Hz paced HL-1 cells

Supplementary video III: Contraction of vCMs under 1Hz pacing

Supplementary video IV: Contraction of aCMs, spontaneous and 1Hz paced after 5s

## Notes

### Competing Interest Statement

The authors have declared no competing interest.

### Funding

- Dutch Research Council: NWA.1389.20.157

